# Variation in Cryptobiosis Potential Among Free-Living Desert Nematode Taxa

**DOI:** 10.64898/2026.12.06.771317

**Authors:** Niclas Mach, Laura C. Pettrich, Karim Gueddach, Mira B. Löwen, Oleksandr Holovachov, Philipp H. Schiffer, Ann-Marie Waldvogel

## Abstract

Desert nematodes face extreme water limitation and locally elevated salinity, yet variation in their capacity to tolerate these conditions remains poorly understood. We investigated salinity and desiccation responses among free-living nematode taxa from the Atacama Desert and other geographical regions, examining mortality, cryptobiotic responses, recovery, reproduction, and desiccation survival. Salinity responses differed significantly among strains and temperatures. In *Acrobeloides tricornis*, high salinity predominantly induced putative cryptobiosis at 16 *^◦^*C, whereas mortality dominated at 22 *^◦^*C. However, only 6 of 269 individuals classified as cryptobiotic recovered following rehydration. Increasing salinity also delayed the first recorded offspring in all three cultivation experiments by 33–47 % per additional 10 PSU, while significantly reducing offspring occurrence in only one experiment. Desiccation survival varied among strains, and preconditioning increased overall survival in *Panagrolaimus*, with higher mean survival in six of seven strains. Our findings demonstrate that stress tolerance in free-living nematodes varies among strains and environmental conditions. Mortality, cryptobiotic responses, recovery, and reproduction reflect distinct aspects of this tolerance, emphasizing the importance of considering multiple physiological responses when assessing nematode persistence in arid environments.

## 1. Introduction

Roundworms (Nematoda) can be found in a large variety of habitats on Earth and constitute a highly diverse and ecologically important group [1, 2]. In soils, free-living nematodes contribute to nutrient cycling, enhance nutrient availability for plants, indirectly influence carbon sequestration and regulate food-web structures, making them a crucial component of soil fauna [2–4]. As the most abundant animal group on Earth, novel nematode species are being described regularly even in conditions that are hostile to most organisms, such as deserts [5–7]. Some desert soils harbor a diverse community of roundworms with various families that exhibit a variety of feeding types, representing different important roles in soil food webs [8–10]. Characterized by severe aridity, the Atacama Desert comprises areas that are salt-enriched and only rarely experience precipitation events [11, 12].

We have recently shown that nematode community composition differs among habitats across the Atacama Desert, with genus richness increasing with precipitation and asexual taxa occurring more frequently at higher elevations, consistent with geographical parthenogenesis [10]. Using morphological and genomic analyses, we have also described distinct *Panagrolaimus* species from the Atacama and Namib Deserts, showing genetic and genomic diversity within a group of nematodes frequently found and adapted to arid and hyperarid regions [7]. These findings raise the question of how desert nematodes cope with water limitation and salt stress in desert ecosystems, such as the hyperarid Atacama Desert. With ongoing aridification of ecosystems, understanding how soil organisms react to changes in water availability and salinity will be important to predict resilience of soil animals in such habitats in the future [13].

One evolutionary strategy used by nematodes and other soil organisms to adapt to deteriorating environmental conditions is cryptobiosis. Cryptobiotic organisms are capable of entering a reversible state without any observable metabolic activity for a prolonged period of time, up to several millennia in the most exceptional cases observed so far [14, 15]. The absence of water can create microhabitats with high accumulation of salts in the soil, similar to those found in hypersaline lakes, where roundworms can enter osmobiosis, a quiescent state that is triggered by salt stress or osmotic pressure [16, 17]. Once conditions are suitable, nematodes exit osmobiosis and resume activity [17]. An analogous response is initiated in the absence of water. Below a certain humidity level, cryptobiotic nematodes withstand severe water limitation through anhydrobiosis and resume metabolic activity, motility and reproduction when conditions are favorable again [18, 19].

Since the time window in which beneficial conditions exist in deserts is often small, the ecological importance of rare advantageous events is very high and they have to be used efficiently. Although osmobiosis and anhydrobiosis both depend on cellular water regulation, they likely involve similar but also distinct metabolic pathways responding to hypertonic conditions [20]. An upregulation of genes responsible for the production of glycerol counteracts osmotic water loss and promotes osmotic homeostasis in *Caenorhabditis elegans* lab cultures and the entomopathogenic nematode *Steinernema carpocapsae* [21, 22]. The physiological mechanisms underlying osmobiosis remain less well characterized in free-living nematodes than those associated with anhydrobiosis, with accumulation of trehalose and LEA proteins being implicated in nematode desiccation tolerance [20, 23, 24].

Salinity and drought responses have been studied in the model nematode *C. elegans*, as well as in entomopathogenic and plant-parasitic nematodes [17, 18, 25, 26]. A recently described *Panagrolaimus* species from the Namib Desert was shown to be capable of surviving complete desiccation [27]. Another study compared cryptobiosis response of three nematode taxa representing different feeding groups [28]. However, differences in the potential and success of cryptobiosis, especially between desert nematode taxa, remain largely unknown.

This study investigated how temperature and increasing salinity affected mortality, cryptobiotic responses and reproduction in Atacama-derived nematode strains and selected reference strains and whether salinity and desiccation tolerance varied among them. Moreover, the effect of preconditioning on desiccation survival was assessed. We hypothesized that cryptobiotic potential and tolerance to salinity and desiccation varied among desert nematode taxa and strains, and that responses within strains depended on environmental conditions. To assess this, salinity dose–response, long-term cultivation and desiccation experiments were conducted.

## 2. Materials and methods

### 2.1. Strain origin and permits

Nematode strains *Panagrolaimus shuimeiren* WWL115 and *Acrobeloides* sp. WWL703 from Namibia were collected under research permit Ref. RPIV01042034 issued by the National Commission on Research, Science and Technology and *Pseudacrobeles tabacum* WWL724 from Namibia under research permit Ref. RA2025/10/28/01 from the same issuing institution. Most Chilean strains were isolated from sites outside national parks, for which no collection permit was required. *Plectus pavus* WWL505 is the only exception for which permission was given by the Corporación Nacional Forestal (CONAF; Permit 09/2023). Remaining strains were isolated before the Nagoya Protocol entered into force and were obtained from laboratory culture collections. *Panagrolaimus einhardi* ES5 originated from Bornheim, Germany.

### 2.2. Cultivation of nematode strains

Nematode strains were cultivated on a 2 % agar culture medium with cholesterol (5 µg/mL final concentration), which was inoculated with *Escherichia coli* strain OP50 as food. Experiments were carried out with 16 strains in total, seven of which were initially sampled in the Atacama Desert, while three originated from the Namib Desert (Table 1, Supplementary Table S1). Eight strains of the genus *Panagrolaimus* represented the family Panagrolaimidae, whereas seven strains represented the family Cephalobidae. The family Plectidae comprised only one strain. The main salinity analysis focused on Atacama-derived *Acrobeloides tricornis* strain WWL709 and *Panagrolaimus* sp. strain WWL002, with *P. einhardi* ES5 serving as a laboratory comparison strain. All cultures were maintained at 21 *^◦^*C prior to experiments. Unless stated otherwise, adult worms were used in the experiments.

**Table 1:** Nematode strains included in the salinity dose–response, recovery, long-term cultivation (CE), and desiccation (D) experiments. CE1–CE3 and D1–D2 denote the individual cultivation and desiccation experiments described in the corresponding Methods sections. All strains originating from Chile were isolated from the Atacama Desert.

| Strain | Species | Origin | Experiment |
|---|---|---|---|
| WWL002 | *Panagrolaimus* sp. | Chile | Dose–response; recovery; CE3; D2 |
| WWL072 | *Panagrolaimus nebliphilus* | Chile | D1; D2 |
| WWL505 | *Plectus pavus* | Chile | Dose–response |
| WWL701 | *Acrobeles* sp. | Chile | D1 |
| WWL702 | *Stegelleta ophioglossa* | Chile | D1 |
| WWL709 | *Acrobeloides tricornis* | Chile | Dose–response; recovery; CE1–2 |
| WWL726 | *Acrobeloides goughiensis* | Chile | Dose–response |
| WWL115 | *Panagrolaimus shuimeiren* | Namibia | D1; D2 |
| WWL703 | *Acrobeloides* sp. | Namibia | D1 |
| WWL724 | *Pseudacrobeles tabacum* | Namibia | D1 |
| JU1365 | *Panagrolaimus* sp. | India | D2 |
| PS1159 | *Panagrolaimus* sp. | USA | D2 |
| QG3759 | *Panagrolaimus* sp. | Ukraine | D2 |
| A. max | *Acrobeloides maximus* | Senegal | Dose–response; recovery |
| DF5050 | *Panagrolaimus superbus* | Iceland | D1 |
| ES5 | *Panagrolaimus einhardi* | Germany | Dose–response; D1; D2 |

### 2.3. Plate preparation for salinity experiments

To assess salinity tolerance in both short-term and long-term experiments, agar plates were prepared with increased salt concentrations. Stock solutions of artificial sea-salt were prepared by dissolving Tropic Marin® Classic sea salt (Dr. Biener GmbH, Wartenberg, Germany) in deionized water (dH_2_O) to obtain the intended salinity. Salinity was measured with a hand-held conductivity meter LF 330 (WTW, Weilheim, Germany). Each stock solution had a starting concentration of 50 PSU (Practical Salinity Unit; 1 PSU referring to around 1 part per thousand). The pH value was adjusted to 7.4. After dilution, salinity was measured again. These solutions were used to prepare 2 % agar plates. After autoclaving, cholesterol (5 µg/mL) was added. The solution was poured into plastic cultivation dishes and the agar plates were seeded with *E. coli* OP50.

### 2.4. Dose–response relationships

Overall, salinity tolerance was analyzed in twelve experimental runs (blocks) comprising six nematode strains and nine strain-temperature combinations across multiple experimental series (Table 1). Salinity experiments were conducted at 22 *^◦^*C or 16 *^◦^*C. *Panagrolaimus* sp. WWL002, *A. maximus* and *A. tricornis* WWL709 each comprised two blocks at 22 *^◦^*C, which were analyzed within the same strain–temperature group, while retaining block identity for the models. Day-14 observations were excluded from this analysis because reproduction meant that counts no longer consistently represented the initially exposed animals. Replicate and individual numbers, tested salinities and temperatures, as well as the observation days for each experimental block are listed in Supplementary Table S2. Nematodes were individually picked onto the prepared salt agar plates. Viability of nematodes was assessed on run-specific observation days (days one, two, four, seven or nine of exposure) by recording motile and non-motile animals. Animals recorded as immobile or curled, but not classified as dead, were categorized as putatively cryptobiotic. Dead worms and, where applicable, cryptobiotic worms were counted separately. For the primary dose–response analysis, animals recorded as dead or cryptobiotic were combined into one category. For *Panagrolaimus* sp. WWL002 and *A. tricornis* WWL709, confirmed deaths and cryptobiotic animals were also evaluated separately on day 4. In the *P. einhardi* ES5 block at 16 *^◦^*C, dead and immobile animals were not distinguished.

To assess recovery of cryptobiotic nematodes, four experimental blocks comprising *Panagrolaimus* sp. WWL002 and *A. tricornis* WWL709 at 16 *^◦^*C and WWL002 and *A. maximus* at 22 *^◦^*C were rehydrated after 14 days of continuous exposure to salinity treatments. Salinity treatments ranged from 0 PSU for the salt-free control to 30 PSU for both WWL002 blocks and to 40 PSU for the other blocks. Recovery was defined as the percentage of cryptobiotic animals that resumed activity after rehydration. Worms were rehydrated by adding 1 mL of M9 buffer to each culture plate [29]. Specimens that were still motile immediately before M9 addition were excluded from the recovery analysis. After two hours, recovery was assessed by counting the number of previously immobile animals that resumed movement. The proportion of plates with at least one recovered worm was compared between the WWL002 blocks at 16 *^◦^*C and 22 *^◦^*C.

### 2.5. Long-term cultivation experiments

In total, three cultivation experiments were evaluated. Cultivation experiments 1 and 2 (CE1 and CE2) were conducted with *A. tricornis* WWL709, while CE3 used *Panagrolaimus* sp. WWL002. The experiments were implemented to assess whether long-term exposure to saline conditions affected reproduction and cryptobiosis. Salinity levels ranged from 0–35 PSU in CE1, 0–15 PSU in CE2 and 0–20 PSU in CE3. All CEs were conducted at 22 *^◦^*C. For CE1, 60 replicates per treatment were prepared, except for 65 replicates at 30 and 35 PSU. For CE2 and CE3, 30 replicates per treatment were prepared. Since both strains are parthenogenetic, lineages were initiated with a single nematode per plate. To continue a lineage, one offspring was transferred to a new plate at the same salinity. The date of first recorded offspring was used for the timing analysis, while transfer of an offspring to start the next generation was generally done with the second or third batch of offspring. First recorded offspring was defined as the first observation of either eggs or juveniles on a plate. Individual lineages were followed up to day 117 in CE1, day 250 in CE2 and day 162 in CE3. CE1 was assessed daily, whereas CE2 and CE3 were documented at less regular intervals. The occurrence of offspring and cryptobiosis was examined in all three cultivation experiments. Each was defined as the proportion of lineages in which offspring or cryptobiosis was recorded at least once. Time to first recorded offspring was calculated for generations with documented offspring. Available plate dates were used as starting dates. Otherwise, the first recorded observation of the generation was used as an approximation.

### 2.6. Desiccation experiments

Overall, two separate desiccation experiments (D1–D2) comprising twelve different nematode strains were conducted to assess survival after desiccation and rehydration (Table 1; Supplementary Fig. S1). Depending on the experiment, samples were either desiccated directly or preconditioned at approximately 97–98 % relative humidity using a saturated K_2_SO_4_ solution before desiccation. Desiccation was performed in sealed desiccators containing 175 g of freshly dried silica beads at <10 % relative humidity (RH). Non-desiccated or non-preconditioned comparison groups were included in each experiment as controls. After rehydration, nematodes showing active movement were classified as alive, whereas immobile individuals were classified as dead. Preconditioning duration, desiccation duration, rehydration medium and rehydration duration differed between the two experimental protocols and are described below.

The first desiccation experiment (D1) was conducted with five replicates per control and desiccation group and carried out with no prior preconditioning step at room temperature. 1 mL of H_2_O was added to each replicate plate, which was swirled afterwards to remove nematodes from the agar medium. Then, 0.5 mL of nematode suspension was transferred to new plastic dishes and moved into the desiccator at <10 % RH. Consequently, multiple life stages were included in the desiccation experiment. After the water evaporated, nematodes were kept dry for 8 h and subsequently rehydrated with M9 buffer for 17 h before counting dead and living worms. Control worms were immediately exposed to M9 buffer and not desiccated.

In a second desiccation experiment (D2), seven *Panagrolaimus* strains were analyzed with three replicates per preconditioning treatment to assess its effect. A nematode suspension was prepared as described for D1 and transferred to 0.45 µm Supor® Membrane Disc Filters (Cytiva, Marlborough, MA, USA). Residual water was removed at 100 mbar using a vacuum pump. Worms were preconditioned in a desiccator with saturated K_2_SO_4_ solution at 21 *^◦^*C for 96 h followed by 48 h of desiccation and 24 h of rehydration with 1 mL of dH_2_O while shaking at 50 rpm. Survival was assessed by counting adult worms and calculating the proportion of living and dead individuals. Worms in the comparison group were not preconditioned but subjected to the same desiccation and rehydration procedure.

### 2.7. Statistical analyses

Statistical analyses were performed using R v.4.5.1 [30]. Figures were generated using the R packages ggplot2 v.4.0.1 [31], patchwork v.1.3.2 [32] and cowplot v.1.2.0 [33]. Where multiple related comparisons were performed, *p*-values were adjusted within each set using the Holm method. Statistical significance was assessed at *α* = 0.05.

#### 2.7.1. Salinity dose–response analysis

For the primary dose–response analysis, all strain–temperature combinations were analyzed using a binomial generalized linear mixed-effects model (GLMM) with a logit link, implemented in glmmTMB v.1.1.14 [34]. Strain–temperature combination, salinity, observation day, and their interactions were included as fixed effects, while plate and experimental block were treated as random effects to account for repeated observations and variation among experimental blocks. Candidate models were evaluated based on convergence, Akaike information criterion (AIC) and simulation-based residual diagnostics with DHARMa v.0.5.0 [35]. The EC_50_ was defined as the salinity at which the GLMM predicted 50 % of nematodes to be dead or cryptobiotic. The 95 % confidence intervals of the predicted dose–response curves were estimated by simulating 2,000 sets of model coefficients, while confidence intervals for the EC_50_ estimates were obtained using 2,000 bootstrap iterations, with the lower confidence limits being restricted to 0 PSU. Differences in salinity responses were tested using joint Wald tests based on the GLMM, both between temperatures within strains and among strains at 22 *^◦^*C.

#### 2.7.2. Mortality, cryptobiosis and recovery

Quasibinomial logistic regression models with a logit link were applied using the glm function in R to separately analyze the proportions of cryptobiotic and dead worms in *Panagrolaimus* sp. WWL002 and *A. tricornis* WWL709. Model predictions are displayed with 95 % confidence intervals. Interaction analyses included all observations within the salinity range shared by the two temperatures for each strain (0–30 PSU for WWL002 and 0–40 PSU for WWL709). Separate models were fitted for mortality and cryptobiosis in each strain to test whether their responses to salinity differed between temperatures. Temperature-associated differences in the relative occurrence of dead and cryptobiotic animals between the two strains were tested across all shared salinity levels (0, 10, 20, 30 PSU) using an additional quasibinomial model. The additional model accounted for differences among the four salinity levels.

The proportions of salinity-exposed plates with at least one previously immobile worm that resumed movement following M9 addition were compared between the WWL002 experiments at 16 and 22 *^◦^*C using Fisher’s exact test. The remaining strain–temperature combinations were evaluated descriptively.

#### 2.7.3. Cultivation experiments

For the cultivation experiments, offspring occurrence was analyzed using binomial logistic regression for CE1 and CE3 and quasibinomial logistic regression for CE2 to account for overdispersion. Salinity effects were assessed using likelihood-ratio tests for CE1 and CE3 and an F-test for CE2. 95 % Wilson confidence intervals were calculated for the proportions of lineages with recorded cryptobiosis and offspring.

Time to first recorded offspring was analyzed among generations with documented offspring using a log-logistic accelerated failure-time model (AFT) implemented in the R package survival v.3.8-3 [36]. Candidate models were compared using AIC. Repeated generations within lineages were accounted for using cluster-robust standard errors. Confidence intervals for the modeled median times were obtained from 1,000 bootstrap iterations in which observations from the same lineage were resampled together.

#### 2.7.4. Desiccation experiments

For the joint analysis of D1 and D2, the numbers of surviving and non-surviving animals in each biological replicate were analyzed using a beta-binomial GLMM with a logit link, implemented in glmmTMB v.1.1.14. The analysis only included samples subjected to desiccation and subsequent rehydration; non-desiccated controls were evaluated descriptively. Experimental protocol, preconditioning and Atacama origin were included as fixed effects, while the strain was included as a random effect. The beta-binomial distribution was selected to account for overdispersion among biological replicates and provided a substantially better fit than an ordinary binomial model based on AIC. Technical repeat counts from the same biological replicate were averaged before analysis. The effects of experimental protocol and Atacama origin were assessed using likelihood-ratio tests. Model fit was evaluated using simulation-based residual diagnostics implemented in DHARMa v.0.5.0.

To calculate relative survival in D1, mean survival after desiccation was expressed as a percentage of mean survival in the corresponding non-desiccated control. Pairwise strain comparisons were performed using a beta-binomial model with strain as a fixed effect. Comparisons were made with two-sided Wald tests and restricted to the four *Panagrolaimus* strains with recorded survivors.

In D2, the overall preconditioning effect was tested using a beta-binomial GLMM with preconditioning as a fixed effect and strain as a random effect. Models with and without preconditioning were compared using a likelihood-ratio test. A separate beta-binomial model included strain, preconditioning and their interaction as fixed effects. Two-sided Wald tests were used to compare survival between preconditioning treatments within each strain and between strains within each treatment.

## 3. Results

We examined salinity responses, recovery and reproduction under prolonged salinity exposure, as well as survival after desiccation in free-living nematode strains from the Atacama Desert and other geographical regions.

### 3.1. Salinity responses differ among nematode strains and temperatures

Across all strains, the proportion of dead and cryptobiotic nematodes generally increased with higher salinities, irrespective of the temperature. However, the intensity of the salinity response varied among strains and temperatures. At 22 *^◦^*C, estimated EC_50_ values ranged from 12.1 PSU for *Panagrolaimus* sp. WWL002 to 27.1 PSU for *Acrobeloides goughiensis* WWL726 (Fig. 1). The salinity response of *Panagrolaimus* sp. WWL002 differed significantly between 16 and 22 *^◦^*C (*p*_adj_ *<* 0.001), with estimated EC_50_ values of 3.7 and 12.1 PSU, respectively (Supplementary Table S3). A comparable temperature-dependent difference was observed for *Acrobeloides tricornis* WWL709, for which the estimated EC_50_ increased from 2.9 PSU at 16 *^◦^*C to 21.8 PSU at 22 *^◦^*C (*p*_adj_ *<* 0.001). However, the EC_50_ estimates at 16 *^◦^*C showed wide confidence intervals, indicating high uncertainty. The salinity response of *P. einhardi* ES5 at 22 *^◦^*C, on the other hand, did not differ significantly from the response at 16 *^◦^*C, with EC_50_ values of 22.5 and 17.4 PSU, respectively (*p*_adj_ = 0.962). Salinity responses differed significantly in six of the 15 pairwise comparisons at 22 *^◦^*C (Supplementary Table S4). Notably, the salinity response of *Panagrolaimus* sp. WWL002 differed significantly from that of *A. tricornis* WWL709 at 22 *^◦^*C (*p*_adj_ = 0.003), which also exhibited the higher estimated EC_50_.

**Figure 1:**
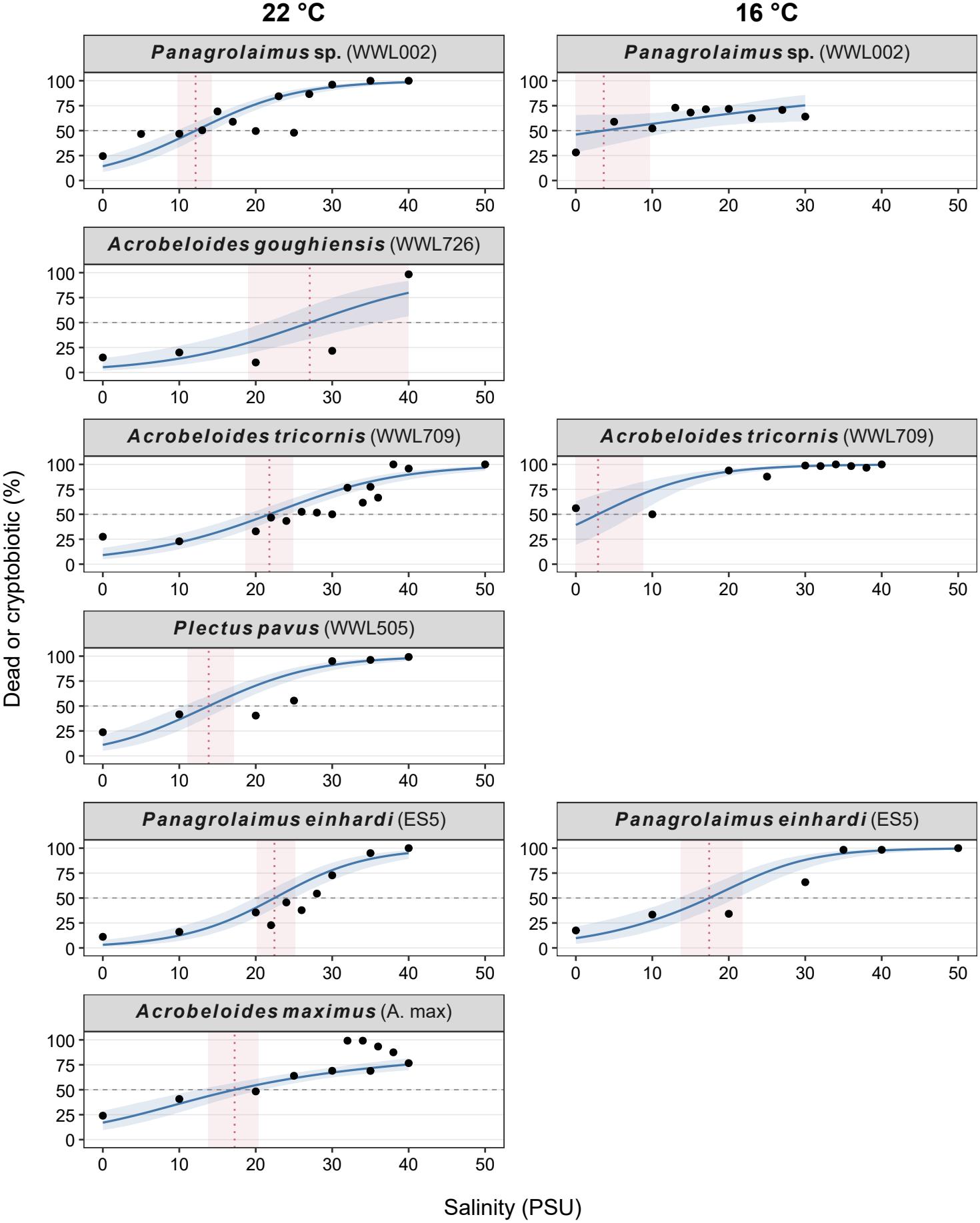
Dose–response relationships of different nematode strains. Dead and cryptobiotic worms were counted after exposure to different salinities. Black points are pooled across replicate plates and observation days. Blue curves are averaged across observation days and represent the percentage of dead/cryptobiotic animals predicted by the binomial generalized linear mixed-effects model (GLMM) with logit link, while the blue shading shows the 95 % confidence intervals. Dotted red lines indicate the EC_50_ values, while the red shading shows their 95 % confidence intervals based on 2,000 bootstrap iterations. Left column shows dose–response curves at 22 *^◦^*C, whereas the right column displays respective strains at 16 *^◦^*C.

To distinguish the contributions of mortality and cryptobiosis to these salinity responses, the two outcomes were examined separately in *Panagrolaimus* sp. WWL002 and *A. tricornis* WWL709 on day 4. While for *Panagrolaimus* sp. WWL002, more dead than cryptobiotic nematodes were counted at both temperatures and at most salinity levels, *A. tricornis* WWL709 revealed a clear distinction between the different temperature treatments (Fig. 2).

**Figure 2:**
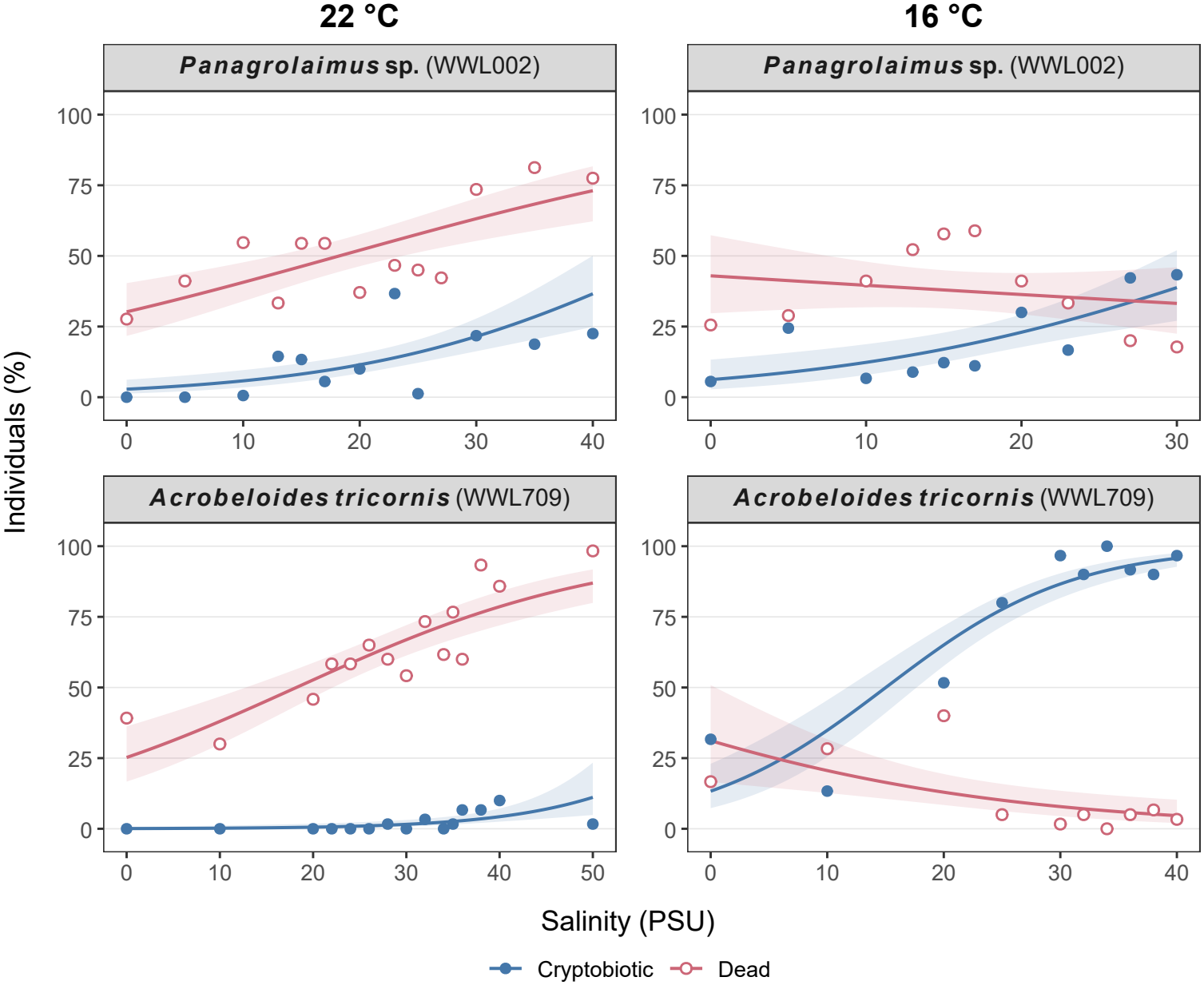
Dose–response relationships of *Panagrolaimus* sp. WWL002 and *Acrobeloides tricornis* WWL709 at 22 *^◦^*C (left) and 16 *^◦^*C (right) after four days of salinity exposure. Open red circles indicate pooled observations of dead nematodes, whereas filled blue points show pooled cryptobiotic worms. Lines show predictions from quasibinomial logistic regression models and shaded areas represent the corresponding 95 % confidence intervals. 0 PSU represents the salt-free control.

For *A. tricornis* WWL709 at 22 *^◦^*C, deaths dominated at high salinities and nematodes in cryptobiosis were first detected at 28 PSU and never exceeded 10.0 % of the total nematode count. In contrast, the count of observed deaths at 16 *^◦^*C decreased with higher salinities to under 6.7 % at 30 PSU and above. The proportion of cryptobiotic nematodes, however, gradually increased with salinity, resulting in a high proportion of cryptobiotic compared to dead nematodes. At 40 PSU, approximately 96.7 % of worms were classified as cryptobiotic at 16 *^◦^*C compared to 10.0 % at 22 *^◦^*C (Supplementary Table S5). The effect of salinity on cryptobiosis did not differ significantly between temperatures for either *Panagrolaimus* sp. WWL002 (*F*_1,76_ = 1.89, *p*_adj_ = 0.173) or *A. tricornis* WWL709 (*F*_1,83_ = 5.43, *p*_adj_ = 0.060). Likewise, the effect of salinity on mortality did not differ significantly between temperatures for *Panagrolaimus* sp. WWL002 (*F*_1,76_ = 5.64, *p*_adj_ = 0.060), but did for *A. tricornis* WWL709 (*F*_1,83_ = 29.39, *p*_adj_ *<* 0.001). However, the temperature-associated shift in the relative occurrence of dead and cryptobiotic animals differed significantly between both strains as well (*F*_1,65_ = 42.82, *p <* 0.001; Supplementary Table S6). Thus, similar overall proportions of dead or cryptobiotic nematodes may conceal different contributions of mortality and cryptobiosis.

To assess whether previously immobile nematodes could resume activity, recovery was examined after rehydration following 14 days of salinity exposure. Recovery was most frequent in *Panagrolaimus* sp. WWL002 at 16 *^◦^*C, where 29 of 122 animals classified as cryptobiotic candidates recovered, compared with none of 37 candidates at 22 *^◦^*C (Supplementary Fig. S2). However, the proportion of plates with recovery did not differ significantly between these blocks (6/20 versus 0/7; Fisher’s exact test, *p* = 0.155). Recovery was less frequent in *A. tricornis* at 16 *^◦^*C (6/269) and *A. maximus* at 22 *^◦^*C (2/245), excluding the 0 PSU control.

### 3.2. Long-term salinity exposure affects reproduction and cryptobiosis

Atacama-derived strains *Panagrolaimus* sp. WWL002 (CE3) and *A. tricornis* WWL709 (CE1–2) were also included in cultivation experiments to assess the impact of long-term salinity exposure on occurrence of offspring and cryptobiosis. While in CE1 55 % of lineages showed offspring in the control, only 18.3 % of lineages showed offspring at 20 PSU and only 1.5 % at 35 PSU, resulting in a significant decrease (*p*_adj_ *<* 0.001; Fig. 3). No significant linear salinity effect was detected in CE2 (*p*_adj_ = 0.446) or CE3 (*p*_adj_ = 0.397). Conversely, observed cryptobiosis increased from 3.3 % at 0 PSU to 21.5 % at 35 PSU. Within the smaller salinity window of CE2, this reversal in relative occurrence was not detected. The proportion of lineages with offspring exceeded the proportion with recorded cryptobiosis across all tested salinities. The same pattern was detected in CE3. Notably, offspring occurrence remained high at 83.3 % at 20 PSU, exceeding the offspring observations at any salinity level in CE1 or CE2, while occurrence of cryptobiosis remained at 10 % or below.

**Figure 3:**
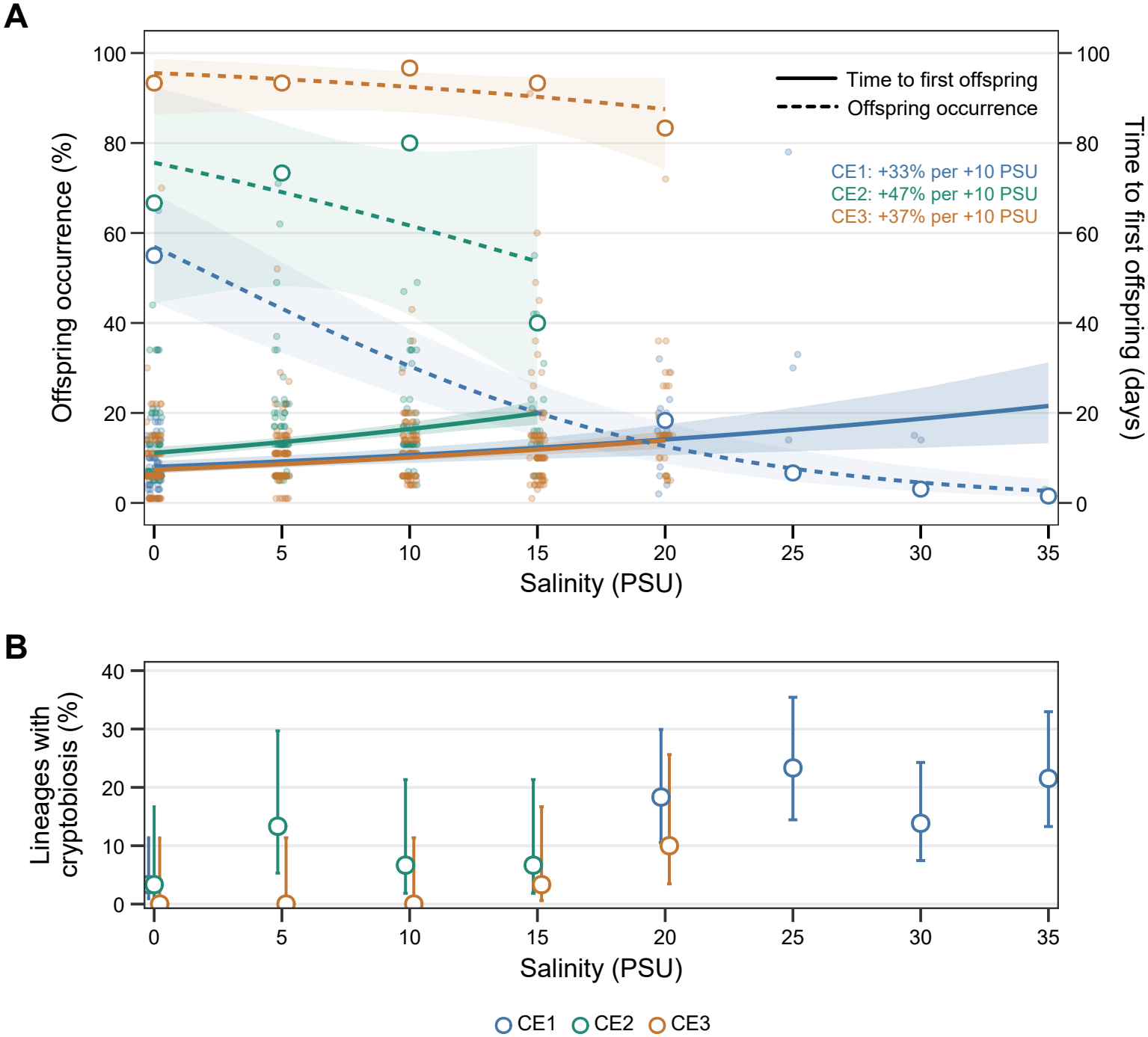
Long-term reproduction and cryptobiosis responses to salinity in three nematode cultivation experiments (CE). CE1 and CE2 were conducted with *A. tricornis* WWL709, whereas CE3 was conducted with *Panagrolaimus* sp. WWL002. A. Proportion of nematode lineages with recorded offspring (left axis) and time until first recorded offspring (right axis). Small points depict individual generations with documented offspring, while open circles indicate offspring proportion. Solid lines show modeled median times from the log-logistic AFT models. Dashed lines show predictions from binomial logistic regression models for CE1 and CE3 and a quasibinomial logistic regression model for CE2. For each CE, the modeled percentage increase in median time per 10 PSU is shown on the right. Shaded areas indicate 95 % confidence intervals. B. Circles represent observed proportions of lineages with recorded cryptobiosis, while error bars indicate Wilson 95 % confidence intervals. 0 PSU represents the salt-free control.

Among generations with documented offspring, the median time to its first observation was additionally examined and increased from eight to 16 days between 0 and 20 PSU in CE1. At higher salinities, only one to four offspring events per level of salinity were recorded and their timing exhibited no consistent pattern. In CE2 and CE3, observed medians increased from seven and six days to 18 and 15 days, respectively. The log-logistic AFT model indicated that the time to the first recorded offspring increased significantly with salinity in all three cultivation experiments with a modeled increase per additional 10 PSU of 33 % in CE1 (*p*_adj_ = 0.003), 47 % in CE2 and 37 % in CE3 (both *p*_adj_ *<* 0.001).

### 3.3. Variation in post-desiccation survival suggests anhydrobiosis as a variable trait

In addition to salinity responses, survival after desiccation and rehydration was examined across two experiments with different nematode strains and experimental protocols. In D1, survival after desiccation and rehydration varied among the eight strains tested without preconditioning (Fig. 4). Only the four *Panagrolaimus* strains contained surviving individuals after desiccation and rehydration (Supplementary Table S7). After desiccation, mean survival was highest in *P. shuimeiren* from Namibia (32.8 %), followed by *P. nebliphilus* from Chile (12.5 %), *P. einhardi* from Germany (10.0 %) and *P. superbus* from Iceland (1.2 %). However, mean survival in the corresponding controls remained below 80 % and was lowest in *P. einhardi* (19.1 %). Consequently, *P. einhardi* showed the highest relative survival rate among the *Panagrolaimus* strains at 52.5 %. Exploratory pairwise comparisons among the four *Panagrolaimus* strains showed significantly higher post-desiccation survival in *P. shuimeiren* WWL115 than in the other three strains. The remaining comparisons were not significant (Supplementary Table S8).

**Figure 4:**
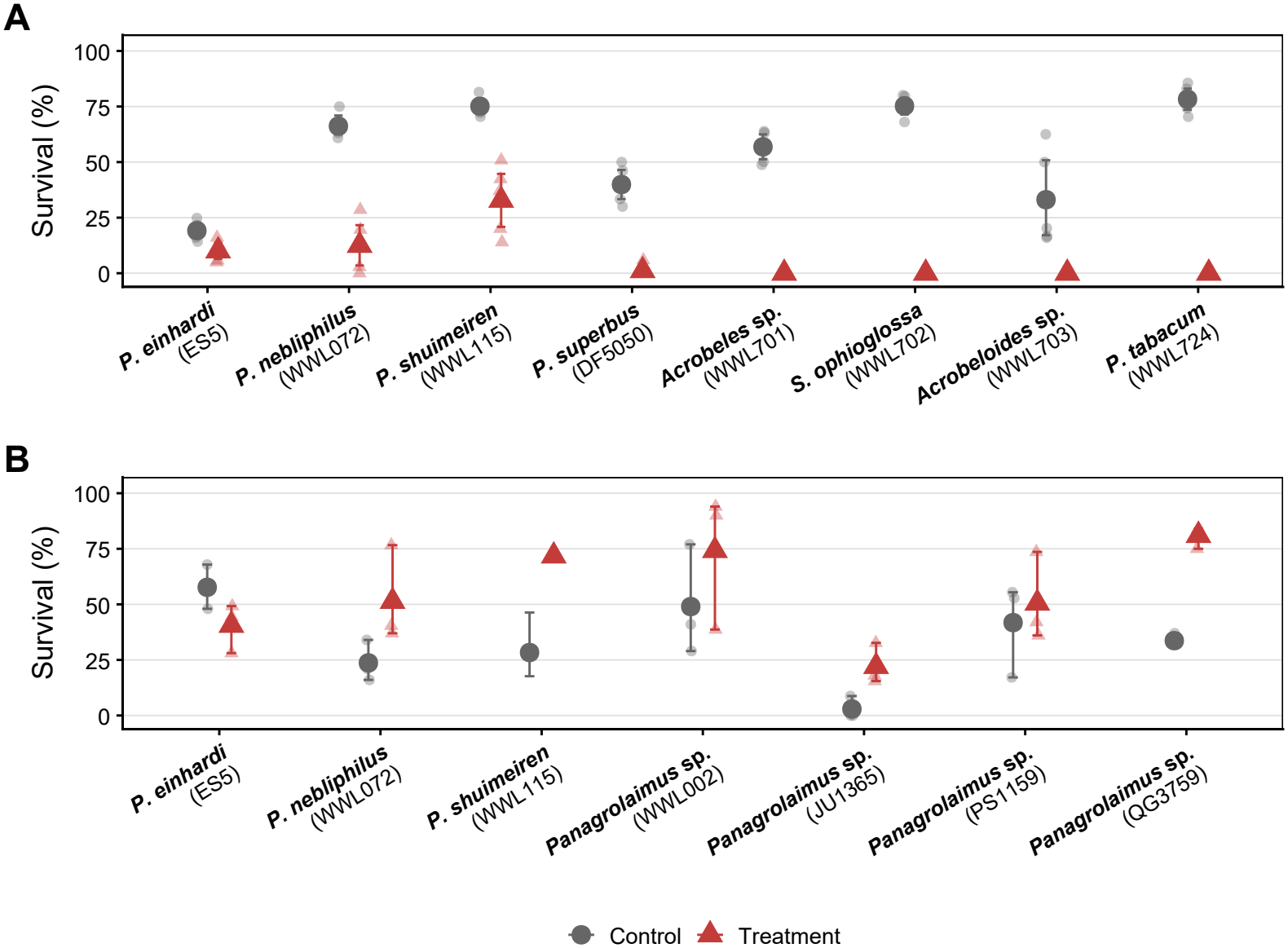
Survival of different nematode strains after desiccation and rehydration. A. Eight strains tested with and without desiccation and without prior preconditioning (D1). B. Seven *Panagrolaimus* strains desiccated after either 0 or 96 h of preconditioning (D2). Small symbols represent individual replicate plates, while large symbols indicate mean survival. Error bars show 95 % bootstrap confidence intervals with 20,000 iterations. Gray circles denote the respective controls, whereas red triangles represent the corresponding treatment.

Preconditioning was associated with higher mean survival in six of the seven strains in the second desiccation experiment (D2). An analysis restricted to D2 supported an overall positive preconditioning effect (*χ*_1_^2^ = 15.32, *p <* 0.001). *P. einhardi* was the only strain with lower survival following preconditioning than without preconditioning (40.6 % versus 57.7 %; Fig. 4; Supplementary Table S9). The largest absolute increase was observed in *Panagrolaimus* sp. strain QG3759, for which survival increased from 33.7 % without preconditioning to 81.0 % following preconditioning. *Panagrolaimus* sp. strain JU1365 showed the lowest survival after preconditioning (22.1 %), but the largest proportional increase relative to the corresponding non-preconditioned group (approximately 7.6-fold). Exploratory within-strain comparisons showed significantly higher survival following preconditioning in *P. shuimeiren* and *Panagrolaimus* sp. strains WWL002, JU1365 and QG3759 after Holm correction, whereas no significant differences were detected in the remaining three strains (Supplementary Table S10). Pairwise comparisons between strains identified four significant differences without preconditioning and five following preconditioning (Supplementary Table S8).

In the joint beta-binomial GLMM for D1 and D2, survival differed between experimental protocols (*χ*_1_^2^ = 6.26, *p* = 0.012), whereas no significant overall difference was detected between Atacama-derived and non-Atacama strains (*χ*_1_^2^ = 0.31, *p* = 0.579). Across both experiments, survival after desiccation and rehydration was observed only in *Panagrolaimus* strains. No survivors were recorded among the other genera under their respective experimental conditions.

## 4. Discussion

The Atacama Desert is characterized by extreme water scarcity and locally high salt concentrations, creating challenging conditions for soil organisms. The occurrence and survival of nematodes in hyperarid environments are facilitated by anhydrobiosis and osmobiosis, allowing them to endure extreme droughts and hypersaline conditions [16, 37]. In this study, we investigated variation in salinity and desiccation responses among free-living nematode strains originating from the Atacama Desert in comparison to strains from other geographical regions. Our results reveal considerable variation in stress tolerance among nematode taxa and strains, as well as heterogeneity among individuals exposed to comparable conditions. At the same time, temperature-dependent salinity responses and improved desiccation survival following preconditioning indicate that the expression and effectiveness of stress responses depend on environmental conditions.

### 4.1. Salinity responses depend on temperature and nematode strain

Salinity responses differed considerably among nematode strains, with temperature strongly influencing the balance between mortality and cryptobiosis. This was particularly evident in *Acrobeloides tricornis* WWL709, where high salinity predominantly induced cryptobiosis at 16 *^◦^*C, whereas mortality dominated at 22 *^◦^*C. Mean annual temperatures at the sampling locations of the investigated Atacama-derived strains are below 22 *^◦^*C [11, 38]. Although these values do not establish their thermal optima, 16 *^◦^*C may represent more favorable physiological conditions, particularly for *A. tricornis*. The increased mortality at 22 *^◦^*C could therefore indicate that additional physiological demands constrain the response to osmotic stress.

The induction of cryptobiosis requires the coordinated regulation of multiple molecular pathways, including osmoregulation, metabolic adjustments, and cellular protection [20–24]. Numerous genes have been associated with anhydrobiotic survival [39], while overlapping molecular responses to osmotic stress and desiccation have been demonstrated in *Caenorhabditis elegans* [40]. Hyperosmotic stress can also cause extensive protein damage [41], and protective responses may involve competing metabolic demands [42].

We therefore hypothesize that simultaneous exposure to elevated salinity and warmer temperatures may constrain the molecular and energetic resources required to induce cryptobiosis, resulting in increased mortality. This suggests that cryptobiotic capacity represents a complex trait whose expression and effectiveness depend on environmental conditions. Whether the observed variation in cryptobiotic responses reflects genetic differences shaped by evolutionary processes, including natural selection and genetic drift, remains unresolved.

### 4.2. Cryptobiotic responses do not necessarily result in successful recovery

The temperature-dependent differences between mortality and cryptobiosis highlight the importance of distinguishing the induction of cryptobiosis from successful recovery. This distinction is also relevant for interpreting our EC_50_ values, which combine dead and cryptobiotic individuals and therefore do not directly represent mortality or survival. Although high salinity predominantly induced cryptobiosis in *A. tricornis* WWL709 at 16 *^◦^*C, only 6 of 269 individuals classified as cryptobiotic resumed activity after rehydration. Recovery was substantially higher in *Panagrolaimus* sp. WWL002, where 29 of 122 individuals recovered under the corresponding temperature treatment.

Successful cryptobiosis requires not only the induction and maintenance of a protective state but also the restoration of physiological activity when conditions improve [14]. Molecular studies in nematodes suggest that recovery involves regulated physiological processes rather than a simple reversal of dormancy [20]. In *Aphelenchoides besseyi*, interference with trehalose metabolism reduced survival under osmotic stress and delayed recovery from osmobiosis [43]. Similarly, recovery from anhydrobiosis has been shown to involve gradual restoration of physiological functions, with nematodes resuming activity over several hours [44].

Our findings therefore suggest that nematode strains may differ not only in their capacity to enter cryptobiosis but also in their ability to recover successfully. As recovery was assessed two hours after rehydration, the observed proportions represent early recovery rather than necessarily the final proportion of survivors. Nevertheless, the marked differences between cryptobiotic responses and subsequent recovery emphasize that both processes need to be considered when evaluating cryptobiosis as an adaptive survival strategy.

### 4.3. Increasing salinity delays reproduction

Prolonged salinity exposure significantly delayed the first recorded offspring in all three cultivation experiments, with increases of 33–47% per additional 10 PSU among generations that produced offspring. However, offspring occurrence decreased significantly only in CE1, whereas reproduction remained comparatively high in *Panagrolaimus* sp. WWL002 even at elevated salinities. This suggests that salinity does not necessarily prevent reproduction but can substantially affect its timing. Thus, short-term physiological responses to salinity do not necessarily reflect reproductive performance under prolonged exposure.

Experimental studies with *C. elegans* provide evidence for different physiological mechanisms underlying these effects. Elevated NaCl concentrations have been shown to delay development and reduce reproductive output [45], while hyperosmotic conditions can directly inhibit egg laying through neuronal and biophysical mechanisms [46]. These findings suggest that osmotic stress can interfere with reproductive processes independently of its effects on survival. However, whether the observed delays in our experiments reflect changes in development, egg laying, or both remains unknown.

In arid environments, reproductive timing may be particularly important because favorable conditions are often restricted to short periods of water availability. Desert nematodes can resume activity following moisture pulses, as demonstrated in the Namib Desert [47]. Delayed offspring production under elevated salinity could therefore reduce reproductive opportunities during these periods, potentially affecting population persistence. Variation in the ability to maintain reproductive performance under osmotic stress may consequently contribute to differences in the success of nematode populations in arid and saline habitats.

### 4.4. Desiccation survival differs among strains and improves with preconditioning

Desiccation survival varied considerably among the investigated nematode strains. In the experiment without preconditioning (D1), surviving individuals were recorded only among *Panagrolaimus* strains, with substantial differences in survival. Previous studies have also demonstrated variation in anhydrobiotic capacity among *Panagrolaimus* species and strains [48]. However, low survival in some non-desiccated controls limits the interpretation of these differences, and the absence of survivors from other genera does not necessarily indicate a general inability to undergo anhydrobiosis.

Preconditioning significantly increased desiccation survival in D2, with higher survival in six of seven *Panagrolaimus* strains. This suggests that gradual dehydration can facilitate the physiological preparation required for successful anhydrobiosis, consistent with previously described protective responses [20, 23, 24, 26]. However, the effect differed among strains, with *P. einhardi* ES5 showing reduced survival following preconditioning. Comparative genomic studies have identified evolutionary signatures associated with cryptobiosis in *Panagrolaimus* [49], suggesting that differences in anhydrobiotic capacity may have a genetic component. Nevertheless, our experiments do not establish the mechanisms underlying the observed variation. Overall, the results indicate that desiccation survival differs among strains and is influenced by the conditions preceding dehydration.

### 4.5. Stress tolerance may influence nematode persistence in desert environments

Our findings suggest that cryptobiotic capacity is a variable physiological trait, with differences among nematode taxa, strains, and even individuals exposed to comparable conditions. Previous studies have demonstrated that anhydrobiotic capacity differs among closely related *Panagrolaimus* strains [48], while comparative genomic analyses identified signatures of selection and gene-family expansions associated with cryptobiosis [49]. Furthermore, artificial selection has been shown to increase desiccation tolerance in nematodes [50]. Together, these previous studies suggest that variation in stress tolerance may have a heritable component and provide a basis for evolutionary adaptation. However, the genetic contribution to the differences observed in our experiments remains unknown.

Importantly, the adaptive significance of cryptobiosis depends not only on surviving unfavorable conditions but also on successful recovery and reproduction. In desert soils, where water availability, temperature, and salinity vary considerably across space and time [12], these abilities may strongly influence population persistence. Previous studies demonstrated that nematode activity responds to moisture availability in the Namib Desert [47], while nematode distributions in the Atacama are associated with climatic and environmental gradients [10]. Variation in stress tolerance, recovery, and reproductive performance may therefore contribute to differences in population persistence and potentially species distributions. Future studies combining genetically characterized strains with measurements of survival, recovery, and reproduction under multiple environmental stressors could help establish the evolutionary and ecological significance of these traits.

## 5. Conclusion

The results of this study suggest variation in salinity and desiccation responses among free-living nematode strains originating from the Atacama Desert and comparative strains from other geographical regions. Tolerance to these stressors differed between analyzed nematode strains and depended on experimental conditions and temperature. Short-term stress responses and long-term reproduction reflect different aspects of this tolerance. Solely enduring the stressor may not guarantee persistence of a population. Individuals also need to recover and reproduce afterwards. How these capabilities interact in natural desert conditions remains to be investigated. Together, these findings highlight variation in stress responses of nematodes and suggest that the capacity to persist in arid environments depends on multiple physiological traits and their interactions with environmental conditions.

## Declaration of generative AI and AI-assisted technologies

During the preparation of this work, the authors used OpenAI’s ChatGPT and Codex, as well as Anthropic’s Claude to assist with data curation, code generation and language refinement. After using these tools, the generated AI-assisted outputs were reviewed, validated and edited if necessary. The authors declare full responsibility for the content of this article.

## CRediT authorship contribution statement

**Niclas Mach:** Conceptualization, Data curation, Formal analysis, Investigation, Methodology, Software, Supervision, Validation, Visualization, Writing – original draft, Writing – review and editing. **Laura C. Pettrich:** Conceptualization, Data curation, Investigation, Methodology, Resources, Supervision, Writing – review and editing. **Karim Gueddach:** Investigation, Methodology, Supervision, Writing – review and editing. **Mira B. Löwen:** Investigation, Writing – review and editing. **Oleksandr Holovachov:** Funding acquisition, Resources, Supervision, Writing – review and editing. **Philipp H. Schiffer:** Funding acquisition, Resources, Supervision, Writing – review and editing. **Ann-Marie Waldvogel:** Conceptualization, Funding acquisition, Resources, Supervision, Writing – original draft, Writing – review and editing.

## Data availability

Raw and curated data, as well as R scripts are publicly available in the following GitHub repository: https://github.com/ni-mac/cryptobiosisvariation

## Acknowledgments

The authors would like to thank Marie-Anne Félix, Paul W. Sternberg, Dave Fitch, Einhard Schierenberg and Sophia C. Tintori for nematode strains JU1365, PS1159, DF5050, ES5 and QG3759, respectively. Further, we would like to thank Rena Ramesberger, Thomas Kühnel and Jonas Lehmann for their contributions to the experimental work and data collection. Statistical analyses and manuscript preparation were conducted at the TUM Limnology Unit.

## References

[1] M. Holterman, M. Schratzberger, J. Helder, Nematodes as evolutionary commuters between marine, freshwater and terrestrial habitats, Biological Journal of the Linnean Society 128 (3) (2019) 756–767. doi:10.1093/biolinnean/blz107.

[2] H. Ferris, Contribution of nematodes to the structure and function of the soil food web, Journal of Nematology 42 (1) (2010) 63–67. URL https://www.ncbi.nlm.nih.gov/pmc/articles/PMC3380510/

[3] M. T. Gebremikael, H. Steel, D. Buchan, W. Bert, S. De Neve, Nematodes enhance plant growth and nutrient uptake under C and N-rich conditions, Scientific Reports 6 (2016) 32862. doi:10.1038/srep32862.

[4] G. Shi, L. Luan, G. Zhu, Z. Zeng, J. Zheng, Y. Shi, B. Sun, Y. Jiang, Interaction between nematodes and bacteria enhances soil carbon sequestration under organic material amendments, Frontiers in Microbiology 14 (2023) 1155088. doi:10.3389/fmicb.2023.1155088.

[5] J. van den Hoogen, S. Geisen, D. Routh, H. Ferris, W. Traunspurger, D. A. Wardle, R. G. M. de Goede, B. J. Adams, W. Ahmad, W. S. Andriuzzi, R. D. Bardgett, M. Bonkowski, R. Campos-Herrera, J. E. Cares, T. Caruso, L. de Brito Caixeta, X. Chen, S. R. Costa, R. Creamer, J. Mauro da Cunha Castro, M. Dam, D. Djigal, M. Escuer, B. S. Griffiths, C. Gutiérrez, K. Hohberg, D. Kalinkina, P. Kardol, A. Kergunteuil, G. Korthals, V. Krashevska, A. A. Kudrin, Q. Li, W. Liang, M. Magilton, M. Marais, J. A. R. Martín, E. Matveeva, E. H. Mayad, C. Mulder, P. Mullin, R. Neilson, T. A. D. Nguyen, U. N. Nielsen, H. Okada, J. E. P. Rius, K. Pan, V. Peneva, L. Pellissier, J. Carlos Pereira da Silva, C. Pitteloud, T. O. Powers, K. Powers, C. W. Quist, S. Rasmann, S. S. Moreno, S. Scheu, H. Setälä, A. Sushchuk, A. V. Tiunov, J. Trap, W. van der Putten, M. Vestergård, C. Villenave, L. Waeyenberge, D. H. Wall, R. Wilschut, D. G. Wright, J.-i. Yang, T. W. Crowther, Soil nematode abundance and functional group composition at a global scale, Nature 572 (7768) (2019) 194–198. doi:10.1038/s41586-019-1418-6.

[6] N. Mach, L. Pettrich, L. Villegas, A.-M. Waldvogel, P. H. Schiffer, O. Holovachov, Description of *Cervidellus hueckeswagensis* sp. nov. and *Stegelleta waltrautae* sp. nov. (Nematoda: Rhabditida: Cephalobidae) from the Atacama Desert in Chile, European Journal of Taxonomy 1012 (2025) 222–238. doi:10.5852/ejt.2025.1012.3051.

[7] L. C. Pettrich, A. Suwanngam, N. Guiglielmoni, N. Ledoux, L. I. Villegas, A. Treonis, L. Stevens, M. Kieninger, M. Paulini, M. Blaxter, A.-M. Waldvogel, O. Holovachov, P. H. Schiffer, *Panagrolaimus einhardi* sp. nov. and two sisters of fortune, Zoological Journal of the Linnean Society 208 (1) (2026) zlag125. doi:10.1093/zoolinnean/zlag125.

[8] S. Pen-Mouratov, M. Rakhimbaev, Y. Steinberger, Seasonal and spatial variation in nematode communities in a Negev Desert ecosystem, Journal of Nematology 35 (2) (2003) 157–166. URL https://pmc.ncbi.nlm.nih.gov/articles/PMC2620630/

[9] A. M. Treonis, K. A. Sutton, S. K. Unangst, J. E. Wren, E. S. Dragan, J. P. McQueen, Soil organic matter determines the distribution and abundance of nematodes on alluvial fans in Death Valley, California, Ecosphere 10 (4) (2019) e02659. doi:10.1002/ecs2.2659.

[10] L. Villegas, L. C. Pettrich, E. Acevedo-Trejos, A. Suwanngam, N. Wassey, M. L. Allende, A. Stoll, O. Holovachov, A.-M. Waldvogel, P. H. Schiffer, Geographic distribution of nematodes in the Atacama is associated with elevation, climate gradients and parthenogenesis, Nature Communications 17 (1) (2026) 424. doi:10.1038/s41467-025-67117-5.

[11] C. P. McKay, E. I. Friedmann, B. Gómez-Silva, L. Cáceres-Villanueva, D. T. Andersen, R. Landheim, Temperature and moisture conditions for life in the extreme arid region of the Atacama Desert: Four years of observations including the El Niño of 1997–1998, Astrobiology 3 (2) (2003) 393–406. doi:10.1089/153110703769016460.

[12] C. Voigt, S. Klipsch, D. Herwartz, G. Chong, M. Staubwasser, The spatial distribution of soluble salts in the surface soil of the Atacama Desert and their relationship to hyperaridity, Global and Planetary Change 184 (2020) 103077. doi:10.1016/j.gloplacha.2019.103077.

[13] S. M. Vicente-Serrano, N. G. Pricope, A. Toreti, E. Morán-Tejeda, J. Spinoni, A. Ocampo-Melgar, E. Archer, A. Diedhiou, T. Mesbahzadeh, N. H. Ravindranath, R. S. Pulwarty, S. Alibakhshi, The global threat of drying lands: Regional and global aridity trends and future projections, A report of the science-policy interface, United Nations Convention to Combat Desertification (UNCCD), Bonn, Germany (2024). URL https://www.unccd.int/sites/default/files/2024-12/aridity_report.pdf

[14] D. Keilin, The Leeuwenhoek Lecture - the problem of anabiosis or latent life: history and current concept, Proceedings of the Royal Society of London. B. Biological Sciences 150 (939) (1959) 149–191. doi:10.1098/rspb.1959.0013.

[15] A. Shatilovich, V. R. Gade, M. Pippel, T. T. Hoffmeyer, A. V. Tchesunov, L. Stevens, S. Winkler, G. M. Hughes, S. Traikov, M. Hiller, E. Rivkina, P. H. Schiffer, E. W. Myers, T. V. Kurzchalia, A novel nematode species from the Siberian permafrost shares adaptive mechanisms for cryptobiotic survival with *c. elegans* dauer larva, PLOS Genetics 19 (7) (2023) e1010798. doi:10.1371/journal.pgen.1010798.

[16] J. Jung, T. Loschko, S. Reich, M. Rassoul-Agha, M. S. Werner, Newly identified nematodes from the Great Salt Lake are associated with microbialites and specially adapted to hypersaline conditions, Proceedings of the Royal Society B: Biological Sciences 291 (2018) (2024) 20232653. doi:10.1098/rspb.2023.2653.

[17] I. Glazer, L. Salame, Osmotic survival of the entomopathogenic nematode *Steinernema carpocapsae*, Biological Control 18 (3) (2000) 251–257. doi: 10.1006/bcon.2000.0814.

[18] I. Glazer, D. Orion, Studies on anhydrobiosis of *Pratylenchus thornei*, Journal of Nematology 15 (3) (1983) 333–338. URL https://pmc.ncbi.nlm.nih.gov/articles/PMC2618301/

[19] A. M. Treonis, D. H. Wall, R. A. Virginia, The use of anhydrobiosis by soil nematodes in the Antarctic Dry Valleys, Functional Ecology 14 (4) (2000) 460–467. doi:10.1046/j.1365-2435.2000.00442.x.

[20] T. Tyson, G. O’Mahony Zamora, S. Wong, M. Skelton, B. Daly, J. T. Jones, E. D. Mulvihill, B. Elsworth, M. Phillips, M. Blaxter, A. M. Burnell, A molecular analysis of desiccation tolerance mechanisms in the anhydrobiotic nematode *Panagrolaimus superbus* using expressed sequenced tags, BMC research notes 5 (2012) 68. doi:10.1186/1756-0500-5-68.

[21] K. P. Choe, Physiological and molecular mechanisms of salt and water homeostasis in the nematode *Caenorhabditis elegans*, American Journal of Physiology-Regulatory, Integrative and Comparative Physiology 305 (3) (2013) R175–R186. doi:10.1152/ajpregu.00109.2013.

[22] L. Qiu, M. J. Lacey, R. A. Bedding, Permeability of the infective juveniles of *Steinernema carpocapsae* to glycerol during osmotic dehydration and its effect on biochemical adaptation and energy metabolism, Comparative Biochemistry and Physiology Part B: Biochemistry and Molecular Biology 125 (3) (2000) 411–419. doi:10.1016/S0305-0491(99)00178-9.

[23] T. Z. Gal, I. Glazer, H. Koltai, An LEA group 3 family member is involved in survival of *C. elegans* during exposure to stress, FEBS Letters 577 (1) (2004) 21–26. doi:10.1016/j.febslet.2004.09.049.

[24] M. A. S. Thorne, H. Kagoshima, M. S. Clark, C. J. Marshall, D. A. Wharton, Molecular analysis of the cold tolerant Antarctic nematode, *Panagrolaimus davidi*, PLOS ONE 9 (8) (2014) e104526. doi:10.1371/journal.pone.0104526.

[25] S. T. Lamitina, R. Morrison, G. W. Moeckel, K. Strange, Adaptation of the nematode *Caenorhabditis elegans* to extreme osmotic stress, American Journal of Physiology-Cell Physiology 286 (4) (2004) C785–C791. doi: 10.1152/ajpcell.00381.2003.

[26] C. Erkut, S. Penkov, H. Khesbak, D. Vorkel, J.-M. Verbavatz, K. Fahmy, T. V. Kurzchalia, Trehalose renders the dauer larva of *Caenorhabditis elegans* resistant to extreme desiccation, Current Biology 21 (15) (2011) 1331–1336. doi:10.1016/j.cub.2011.06.064.

[27] C. J. Rawson, L. Nemmers, S. Criswell, A. B. Smythe, A. K. Burke, E. Marais, G. Maggs-Kölling, A. M. Treonis, Description of *Panagrolaimus namibiensis* n. sp. (Rhabditida: Panagrolaimidae), an anhydrobiotic nematode from the Namib Desert of Namibia, Journal of Nematology 56 (1) (2024) 20240039. doi:10.2478/jofnem-2024-0039.

[28] Y. Demeure, D. W. Freckman, S. D. Van Gundy, Anhydrobiotic coiling of nematodes in soil, Journal of Nematology 11 (2) (1979) 189–195.

[29] T. Stiernagle, Maintenance of *C. elegans*, in: WormBook: The Online Review of C. elegans Biology, WormBook, Pasadena, CA, 2006, pp. 1–11. doi:10.1895/wormbook.1.101.1.

[30] R Core Team, R: A Language and Environment for Statistical Computing, R Foundation for Statistical Computing, Vienna, Austria (2025). URL https://www.R-project.org/

[31] H. Wickham, ggplot2: Elegant Graphics for Data Analysis, Springer-Verlag New York, 2016. URL https://ggplot2.tidyverse.org

[32] T. L. Pedersen, patchwork: The Composer of Plots, r package version 1.3.2 (2025). doi:10.32614/CRAN.package.patchwork.

[33] C. O. Wilke, cowplot: Streamlined Plot Theme and Plot Annotations for ‘ggplot2’, r package version 1.2.0 (2025). doi:10.32614/CRAN.package.cowplot.

[34] M. E. Brooks, K. Kristensen, K. J. v. Benthem, A. Magnusson, C. W. Berg, A. Nielsen, H. J. Skaug, M. Mächler, B. M. Bolker, glmmTMB balances speed and flexibility among packages for zero-inflated generalized linear mixed modeling, The R Journal 9 (2) (2017) 378–400. doi: 10.32614/RJ-2017-066.

[35] F. Hartig, DHARMa: Residual Diagnostics for Hierarchical (Multi-Level / Mixed) Regression Models, r package version 0.5.0 (2026). doi: 10.32614/CRAN.package.DHARMa.

[36] T. M. Therneau, A Package for Survival Analysis in R, r package version 3.8-3 (2024). URL https://CRAN.R-project.org/package=survival

[37] A. C. Stewart, Experiments on anhydrobiosis in Acrobeloides nanus (de Man, 1880) Anderson, 1986. (Nematoda), Nematologica 35 (4) (1989) 489–491. doi:10.1163/002825989X00232.

[38] D. N. Karger, O. Conrad, J. Böhner, T. Kawohl, H. Kreft, R. W. Soria-Auza, N. E. Zimmermann, H. P. Linder, M. Kessler, Climatologies at high resolution for the earth’s land surface areas, Scientific Data 4 (1) (2017) 170122. doi:10.1038/sdata.2017.122.

[39] C. C. S. Evangelista, G. V. Guidelli, G. Borges, T. F. Araujo, T. A. J. de Souza, U. P. d. C. Neves, A. Tunnacliffe, T. C. Pereira, Multiple genes contribute to anhydrobiosis (tolerance to extreme desiccation) in the nematode *Panagrolaimus superbus*, Genetics and Molecular Biology 40 (2017) 790–802. doi:10.1590/1678-4685-GMB-2017-0030.

[40] V. R. Gade, S. Traikov, J. Oertel, K. Fahmy, T. V. Kurzchalia, *C. elegans* possess a general program to enter cryptobiosis that allows dauer larvae to survive different kinds of abiotic stress, Scientific Reports 10 (2020) 13466. doi:10.1038/s41598-020-70311-8.

[41] K. Burkewitz, K. Choe, K. Strange, Hypertonic stress induces rapid and widespread protein damage in *C. elegans*, American Journal of Physiology-Cell Physiology 301 (3) (2011) C566–C576. doi:10.1152/ajpcell.00030.2011.

[42] H. N. Frazier, M. B. Roth, Adaptive sugar provisioning controls survival of *C. elegans* embryos in adverse environments, Current Biology 19 (10) (2009) 859–863. doi:10.1016/j.cub.2009.03.066.

[43] Q. Chen, D. Li, F. Wang, R. Zhang, Y. Ling, Trehalose metabolism genes of *Aphelenchoides besseyi* (Nematoda: Aphelenchoididae) in hypertonic osmotic pressure survival, Biology Open 6 (5) (2017) 664–672. doi: 10.1242/bio.023267.

[44] C. M. Preston, A. F. Bird, Physiological and morphological changes associated with recovery from anabiosis in the dauer larva of the nematode *Anguina agrostis*, Parasitology 95 (1) (1987) 125–133. doi:10.1017/S0031182000057607.

[45] F. Pohl, B. M. Egan, D. L. Schneider, M. C. Mosley, M. A. Garcia, S. Hou, C.-H. Chiu, K. Kornfeld, Environmental NaCl affects *Caenorhabditis elegans* development and aging, Genetics 231 (2) (2025) iyaf139. doi: 10.1093/genetics/iyaf139.

[46] E. Medrano, K. Jendrick, J. McQuirter, C. Moxham, D. Rajic, L. Rosendorf, L. Stilman, D. Wilright, K. M. Collins, Osmolarity regulates *Caenorhabditis elegans* egg-laying behavior via chemosensory and biophysical mechanisms, Journal of Experimental Biology 228 (21) (2025) jeb250132. doi:10.1242/jeb.250132.

[47] A. M. Treonis, E. Marais, G. Maggs-Kölling, Nematode communities indicate diverse soil functioning across a fog gradient in the Namib Desert gravel plains, Ecology and Evolution 12 (6) (2022) e9013. doi: 10.1002/ece3.9013.

[48] A. J. Shannon, J. A. Browne, J. Boyd, D. A. Fitzpatrick, A. M. Burnell, The anhydrobiotic potential and molecular phylogenetics of species and strains of *Panagrolaimus* (Nematoda, Panagrolaimidae), Journal of Experimental Biology 208 (2005) 2433–2445. doi:10.1242/jeb.01629.

[49] P. H. Schiffer, E. G. Danchin, A. M. Burnell, C. J. Creevey, S. Wong, I. Dix, G. O’Mahony, B. A. Culleton, C. Rancurel, G. Stier, E. A. Martínez-Salazar, A. Marconi, U. Trivedi, M. Kroiher, M. A. Thorne, E. Schierenberg, T. Wiehe, M. Blaxter, Signatures of the evolution of parthenogenesis and cryptobiosis in the genomes of panagrolaimid nematodes, iScience 21 (2019) 587–602. doi:10.1016/j.isci.2019.10.039.

[50] S. Anbesse, N. H. Sumaya, A. V. Dörfler, O. Strauch, R.-U. Ehlers, Selective breeding for desiccation tolerance in liquid culture provides genetically stable inbred lines of the entomopathogenic nematode *Heterorhabditis bacteriophora*, Applied Microbiology and Biotechnology 97 (2) (2013) 731–739. doi:10.1007/s00253-012-4227-5.

