## Supplementary Material for "Variation in Cryptobiosis Potential Among Free-Living Desert Nematode Taxa"

| Experiment | Preconditioning comparison | Desiccation comparison | Desiccation conditions | Rehydration |
| --- | --- | --- | --- | --- |
| Desiccation experiment 1 (D1) | None | Non-desiccated control vs desiccated treatment | 8 h<br><10% RH | M9 buffer<br>17 h |
| Desiccation experiment 2 (D2) | 0 h vs 96 h<br>97–98% RH | Both groups desiccated | 48 h<br><10% RH | $dH_2O$, 24 h<br>shaking at 50 rpm |

Figure S1: Schematic overview of the two desiccation experiments (D1–D2), including preconditioning, desiccation and rehydration conditions. Survival was assessed based on nematode movement after rehydration.

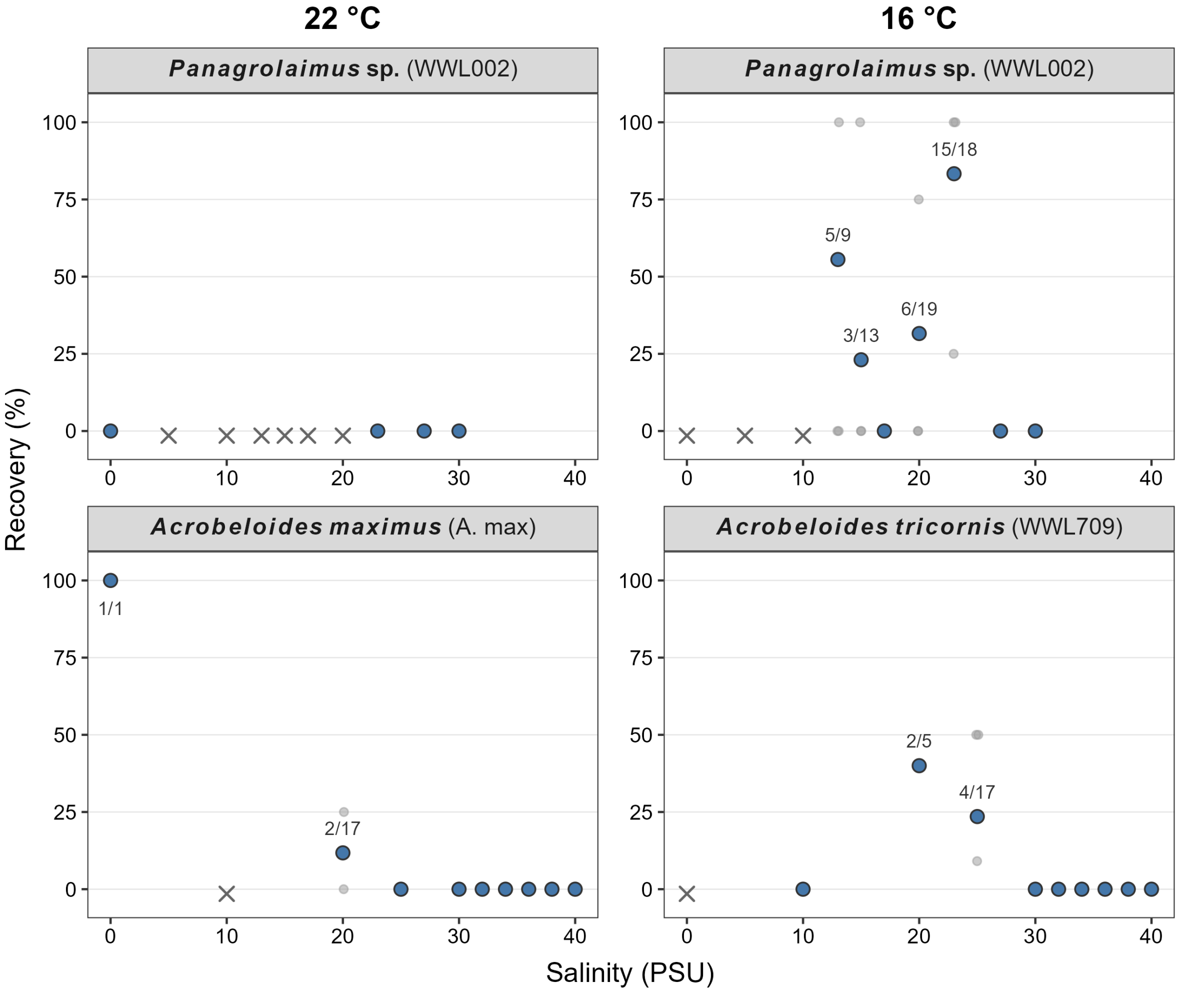


Figure S2: Recovery following M9 addition after 14 days of salinity exposure of *Panagrolaimus* sp. WWL002, *Acrobeloides maximus* and *Acrobeloides tricornis* WWL709. Recovery was defined as the resumption of movement by previously immobile worms within two hours after M9 addition. Large blue points represent pooled recovery among worms classified as cryptobiotic before M9 addition, whereas small gray points show individual plates. Labels indicate recovered animals relative to the number of cryptobiotic candidates. Crosses mark tested salinities without cryptobiotic candidates. The 0 PSU treatment represents the salt-free control.

Table S1: Geographic origin of the Atacama-derived nematode strains included in this study. Coordinates were unavailable for the remaining strains.

| Strain | Species | Latitude | Longitude | Elevation (m) |
|---|---|---:|---:|---:|
| WWL002 | *Panagrolaimus* sp. | -20.339722 | -68.975278 | 4195 |
| WWL072 | *Panagrolaimus nebliphilus* | -25.235000 | -70.425278 | 220 |
| WWL505 | *Plectus pavus* | -20.678611 | -68.705833 | 3704 |
| WWL701 | *Acrobeles* sp. | -27.794167 | -71.044722 | 218 |
| WWL702 | *Stegelleta ophioglossa* | -27.793889 | -71.048333 | 196 |
| WWL709 | *Acrobeloides tricornis* | -24.772778 | -70.532222 | 240 |
| WWL726 | *Acrobeloides goughiensis* | -19.807222 | -69.677778 | 1230 |

Table S2: Experimental design of the twelve salinity dose–response blocks. Each row represents one experimental block. Replicates × animals indicates the number of plates × nematodes per plate.

| Strain, temperature | Salinities (PSU) | Replicates × animals | Observation days |
|---|---|---|---|
| WWL002, 22 °C | 0, 5, 10, 13, 15, 17, 20, 23, 27, 30 | 3 × 30 | 4, 7, 9 |
| WWL002, 22 °C | 0, 10, 20, 25, 30, 35, 40 | 4 × 20 | 1, 4, 7 |
| WWL002, 16 °C | 0, 5, 10, 13, 15, 17, 20, 23, 27, 30 | 3 × 30 | 4, 7, 9 |
| WWL505, 22 °C | 0, 10, 20, 25, 30, 35, 40 | 4 × 20 | 1, 4, 7 |
| WWL709, 22 °C | 0, 10, 20, 22, 24, 26, 28, 30, 35, 40 | 3 × 20 | 1, 4 |
| WWL709, 22 °C | 0, 10, 20, 30, 32, 34, 36, 38, 40, 50 | 3 × 20 | 1, 4 |
| WWL709, 16 °C | 0, 10, 20, 25, 30, 32, 34, 36, 38, 40 | 3 × 20 | 4, 7, 9 |
| WWL726, 22 °C | 0, 10, 20, 30, 40 | 3 × 20 | 1, 4 |
| A. max, 22 °C | 0, 10, 20, 25, 30, 32, 34, 36, 38, 40 | 3 × 20 | 4, 7 |
| A. max, 22 °C | 0, 10, 20, 25, 30, 35, 40 | 3 × 20 | 1, 4, 7 |
| ES5, 22 °C | 0, 10, 20, 22, 24, 26, 28, 30, 35, 40 | 3 × 20 | 1, 2, 4 |
| ES5, 16 °C | 0, 10, 20, 30, 35, 40, 50 | 3 × 20 | 1, 4 |

Table S3: Estimated salinity concentrations at which 50 % of animals were predicted to be dead or cryptobiotic ($EC_{50}$) for each nematode strain and exposure temperature. Estimates were derived from the binomial generalized linear mixed-effects model after averaging predictions across the available observation days. Confidence intervals were obtained from 2,000 bootstrap iterations. Negative lower confidence limits for WWL002 and WWL709 at 16 °C were limited to 0 PSU for reporting.

| Strain and temperature | $EC_{50}$ (PSU) | Bootstrap 95 % CI (PSU) |
|---|---:|---:|
| WWL002, 22 °C | 12.1 | 9.8–14.3 |
| WWL002, 16 °C | 3.7 | 0–9.7 |
| WWL505, 22 °C | 13.9 | 11.1–17.1 |
| WWL709, 22 °C | 21.8 | 18.7–24.9 |
| WWL709, 16 °C | 2.9 | 0–8.8 |
| WWL726, 22 °C | 27.1 | 19.1–46.9 |
| A. max, 22 °C | 17.2 | 13.8–20.3 |
| ES5, 22 °C | 22.5 | 20.1–25.2 |
| ES5, 16 °C | 17.4 | 13.8–21.8 |

Table S4: Pairwise comparisons of salinity-response patterns among temperatures and nematode strains. Wald tests evaluated differences in the salinity effect and its interaction with the observation day in the binomial GLMM. The reported $p$-values were Holm-adjusted.

| Comparison | $\chi^2$ | df | $p_{\text{adj}}$ |
| --- | --- | --- | --- |
| *Temperature comparisons within strains* | | | |
| WWL002: 22 vs. 16 °C | 20.81 | 2 | $< 0.001$ |
| WWL709: 22 vs. 16 °C | 15.79 | 2 | $< 0.001$ |
| ES5: 22 vs. 16 °C | 0.08 | 2 | 0.962 |
| *Strain comparisons at 22 °C* | | | |
| WWL002 vs. WWL505 | 2.21 | 2 | 0.612 |
| WWL002 vs. WWL709 | 16.11 | 2 | 0.003 |
| WWL002 vs. WWL726 | 3.61 | 2 | 0.612 |
| WWL002 vs. A. max | 44.26 | 2 | $< 0.001$ |
| WWL002 vs. ES5 | 6.61 | 2 | 0.220 |
| WWL505 vs. WWL709 | 19.54 | 2 | $< 0.001$ |
| WWL505 vs. WWL726 | 2.98 | 2 | 0.612 |
| WWL505 vs. A. max | 23.43 | 2 | $< 0.001$ |
| WWL505 vs. ES5 | 10.20 | 2 | 0.055 |
| WWL709 vs. WWL726 | 4.48 | 2 | 0.534 |
| WWL709 vs. A. max | 59.59 | 2 | $< 0.001$ |
| WWL709 vs. ES5 | 3.75 | 2 | 0.612 |
| WWL726 vs. A. max | 7.82 | 2 | 0.144 |
| WWL726 vs. ES5 | 8.03 | 2 | 0.144 |
| A. max vs. ES5 | 38.58 | 2 | $< 0.001$ |

Table S5: Confirmed deaths and cryptobiotic animals in WWL002 and WWL709 after four days of salinity exposure. Counts were pooled across replicate plates within each strain–temperature–salinity combination. $N$ denotes the total number of animals evaluated on day 4.

| Strain | Temperature (°C) | Salinity (PSU) | Confirmed dead ($n$) | Cryptobiotic animals ($n$) | Animals evaluated ($N$) |
|---|---:|---:|---:|---:|---:|
| WWL002 | 22 | 0 | 47 | 0 | 170 |
| WWL002 | 22 | 5 | 37 | 0 | 90 |
| WWL002 | 22 | 10 | 93 | 1 | 170 |
| WWL002 | 22 | 13 | 30 | 13 | 90 |
| WWL002 | 22 | 15 | 49 | 12 | 90 |
| WWL002 | 22 | 17 | 49 | 5 | 90 |
| WWL002 | 22 | 20 | 63 | 17 | 170 |
| WWL002 | 22 | 23 | 42 | 33 | 90 |
| WWL002 | 22 | 25 | 36 | 1 | 80 |
| WWL002 | 22 | 27 | 38 | 38 | 90 |
| WWL002 | 22 | 30 | 125 | 37 | 170 |
| WWL002 | 22 | 35 | 65 | 15 | 80 |
| WWL002 | 22 | 40 | 62 | 18 | 80 |
| WWL002 | 16 | 0 | 23 | 5 | 90 |
| WWL002 | 16 | 5 | 26 | 22 | 90 |
| WWL002 | 16 | 10 | 37 | 6 | 90 |
| WWL002 | 16 | 13 | 47 | 8 | 90 |
| WWL002 | 16 | 15 | 52 | 11 | 90 |
| WWL002 | 16 | 17 | 53 | 10 | 90 |
| WWL002 | 16 | 20 | 37 | 27 | 90 |
| WWL002 | 16 | 23 | 30 | 15 | 90 |
| WWL002 | 16 | 27 | 18 | 38 | 90 |
| WWL002 | 16 | 30 | 16 | 39 | 90 |
| WWL709 | 22 | 0 | 47 | 0 | 120 |
| WWL709 | 22 | 10 | 36 | 0 | 120 |
| WWL709 | 22 | 20 | 55 | 0 | 120 |
| WWL709 | 22 | 22 | 35 | 0 | 60 |
| WWL709 | 22 | 24 | 35 | 0 | 60 |
| WWL709 | 22 | 26 | 39 | 0 | 60 |
| WWL709 | 22 | 28 | 36 | 1 | 60 |
| WWL709 | 22 | 30 | 65 | 0 | 120 |
| WWL709 | 22 | 32 | 44 | 2 | 60 |
| WWL709 | 22 | 34 | 37 | 0 | 60 |
| WWL709 | 22 | 35 | 46 | 1 | 60 |
| WWL709 | 22 | 36 | 36 | 4 | 60 |
| WWL709 | 22 | 38 | 56 | 4 | 60 |
| WWL709 | 22 | 40 | 103 | 12 | 120 |
| WWL709 | 22 | 50 | 59 | 1 | 60 |
| WWL709 | 16 | 0 | 10 | 19 | 60 |
| WWL709 | 16 | 10 | 17 | 8 | 60 |
| WWL709 | 16 | 20 | 24 | 31 | 60 |
| WWL709 | 16 | 25 | 3 | 48 | 60 |
| WWL709 | 16 | 30 | 1 | 58 | 60 |
| WWL709 | 16 | 32 | 3 | 54 | 60 |
| WWL709 | 16 | 34 | 0 | 60 | 60 |
| WWL709 | 16 | 36 | 3 | 55 | 60 |
| WWL709 | 16 | 38 | 4 | 54 | 60 |
| WWL709 | 16 | 40 | 2 | 58 | 60 |

Table S6: Tests of salinity × temperature interactions for mortality and cryptobiosis in WWL002 and WWL709 after four days of salinity exposure using quasibinomial logistic regression models. Interaction tests used the overlapping salinity ranges (0–30 PSU for WWL002 and 0–40 PSU for WWL709). Interaction test $P$-values were Holm-adjusted. The additional composition test assessed whether the temperature-associated change in the relative proportions of dead and cryptobiotic animals differed between strains. This test was restricted to the shared salinity levels of 0, 10, 20 and 30 PSU.

| Response | Comparison | $F$ | df | $p$-value |
| --- | --- | ---: | ---: | ---: |
| Cryptobiosis | WWL002: salinity × temperature | 1.89 | 1, 76 | $p_{\text{adj}} = 0.173$ |
| Cryptobiosis | WWL709: salinity × temperature | 5.43 | 1, 83 | $p_{\text{adj}} = 0.060$ |
| Mortality | WWL002: salinity × temperature | 5.64 | 1, 76 | $p_{\text{adj}} = 0.060$ |
| Mortality | WWL709: salinity × temperature | 29.39 | 1, 83 | $p_{\text{adj}} < 0.001$ |
| Dead versus cryptobiotic | Strain × temperature | 42.82 | 1, 65 | $p < 0.001$ |

Table S7: Survival of nematodes in D1. Values are unweighted means across biological replicate plates, with 95 % confidence intervals obtained from 20,000 bootstrap resamples. Each group comprised five biological replicates.

| Species (strain) | Treatment | Animals | Survival (%) | 95 % CI |
| --- | --- | ---: | ---: | ---: |
| *P. nebliphilus* (WWL072) | Not desiccated | 146 | 66.2 | 62.5–71.0 |
| *P. nebliphilus* (WWL072) | Desiccated | 152 | 12.5 | 3.5–21.6 |
| *Acrobeles* sp. (WWL701) | Not desiccated | 1306 | 56.9 | 51.3–62.5 |
| *Acrobeles* sp. (WWL701) | Desiccated | 1445 | 0.0 | 0.0–0.0 |
| *S. ophioglossa* (WWL702) | Not desiccated | 4954 | 75.3 | 71.4–78.9 |
| *S. ophioglossa* (WWL702) | Desiccated | 5566 | 0.0 | 0.0–0.0 |
| *P. shuimeiren* (WWL115) | Not desiccated | 425 | 75.1 | 72.0–78.6 |
| *P. shuimeiren* (WWL115) | Desiccated | 417 | 32.8 | 20.8–44.7 |
| *Acrobeloides* sp. (WWL703) | Not desiccated | 292 | 33.1 | 17.1–50.8 |
| *Acrobeloides* sp. (WWL703) | Desiccated | 232 | 0.0 | 0.0–0.0 |
| *P. tabacum* (WWL724) | Not desiccated | 1753 | 78.3 | 73.5–83.1 |
| *P. tabacum* (WWL724) | Desiccated | 2257 | 0.0 | 0.0–0.0 |
| *P. superbus* (DF5050) | Not desiccated | 54 | 39.9 | 33.3–46.5 |
| *P. superbus* (DF5050) | Desiccated | 60 | 1.2 | 0.0–3.5 |
| *P. einhardi* (ES5) | Not desiccated | 3623 | 19.1 | 15.9–22.4 |
| *P. einhardi* (ES5) | Desiccated | 4316 | 10.0 | 6.5–13.6 |

Table S8: Pairwise strain comparisons of post-desiccation survival from beta-binomial models. Comparisons included four *Panagrolaimus* strains with survivors in D1 and seven strains within each preconditioning condition in D2. Odds ratios (OR) compare survival odds in the first strain with those in the second strain. Confidence intervals are unadjusted 95 % Wald intervals. Wald $p$-values were Holm-adjusted separately across six comparisons in D1 and 42 comparisons in D2. Comparisons concern absolute post-desiccation survival, without normalization to controls.

| Exp. | Preconditioning | Comparison | OR | 95 % CI | $p_{\text{adj}}$ |
|---|---|---|---|---|---|
| D1 | None | WWL072 vs. WWL115 | 0.28 | 0.12–0.62 | 0.008 |
| D1 | None | WWL072 vs. DF5050 | 7.29 | 0.89–59.85 | 0.193 |
| D1 | None | WWL072 vs. ES5 | 1.24 | 0.52–2.95 | 0.621 |
| D1 | None | WWL115 vs. DF5050 | 26.24 | 3.42–201.21 | 0.008 |
| D1 | None | WWL115 vs. ES5 | 4.48 | 2.27–8.84 | $< 0.001$ |
| D1 | None | DF5050 vs. ES5 | 0.17 | 0.02–1.32 | 0.193 |
| D2 | None | WWL002 vs. WWL072 | 2.90 | 1.08–7.76 | 0.755 |
| D2 | None | WWL002 vs. WWL115 | 2.43 | 0.93–6.33 | 1.000 |
| D2 | None | WWL002 vs. JU1365 | 51.34 | 6.68–394.62 | 0.006 |
| D2 | None | WWL002 vs. PS1159 | 1.42 | 0.57–3.56 | 1.000 |
| D2 | None | WWL002 vs. QG3759 | 1.82 | 0.70–4.71 | 1.000 |
| D2 | None | WWL002 vs. ES5 | 0.73 | 0.29–1.83 | 1.000 |
| D2 | None | WWL072 vs. WWL115 | 0.84 | 0.30–2.32 | 1.000 |
| D2 | None | WWL072 vs. JU1365 | 17.72 | 2.24–139.90 | 0.198 |
| D2 | None | WWL072 vs. PS1159 | 0.49 | 0.18–1.31 | 1.000 |
| D2 | None | WWL072 vs. QG3759 | 0.63 | 0.23–1.73 | 1.000 |
| D2 | None | WWL072 vs. ES5 | 0.25 | 0.09–0.67 | 0.192 |
| D2 | None | WWL115 vs. JU1365 | 21.16 | 2.71–165.06 | 0.118 |
| D2 | None | WWL115 vs. PS1159 | 0.59 | 0.23–1.53 | 1.000 |
| D2 | None | WWL115 vs. QG3759 | 0.75 | 0.28–2.01 | 1.000 |
| D2 | None | WWL115 vs. ES5 | 0.30 | 0.11–0.78 | 0.359 |
| D2 | None | JU1365 vs. PS1159 | 0.03 | 0.00361–0.21 | 0.021 |
| D2 | None | JU1365 vs. QG3759 | 0.04 | 0.00455–0.28 | 0.048 |
| D2 | None | JU1365 vs. ES5 | 0.01 | 0.00184–0.11 | 0.002 |
| D2 | None | PS1159 vs. QG3759 | 1.28 | 0.50–3.30 | 1.000 |
| D2 | None | PS1159 vs. ES5 | 0.51 | 0.20–1.28 | 1.000 |
| D2 | None | QG3759 vs. ES5 | 0.40 | 0.15–1.03 | 1.000 |
| D2 | 96 h | WWL002 vs. WWL072 | 3.50 | 1.27–9.63 | 0.359 |
| D2 | 96 h | WWL002 vs. WWL115 | 1.61 | 0.56–4.58 | 1.000 |
| D2 | 96 h | WWL002 vs. JU1365 | 12.36 | 4.21–36.31 | $< 0.001$ |
| D2 | 96 h | WWL002 vs. PS1159 | 3.61 | 1.31–9.91 | 0.357 |
| D2 | 96 h | WWL002 vs. QG3759 | 1.00 | 0.34–2.98 | 1.000 |
| D2 | 96 h | WWL002 vs. ES5 | 5.28 | 1.91–14.58 | 0.047 |
| D2 | 96 h | WWL072 vs. WWL115 | 0.46 | 0.18–1.18 | 1.000 |
| D2 | 96 h | WWL072 vs. JU1365 | 3.54 | 1.34–9.35 | 0.328 |
| D2 | 96 h | WWL072 vs. PS1159 | 1.03 | 0.42–2.54 | 1.000 |
| D2 | 96 h | WWL072 vs. QG3759 | 0.29 | 0.11–0.78 | 0.359 |
| D2 | 96 h | WWL072 vs. ES5 | 1.51 | 0.61–3.74 | 1.000 |
| D2 | 96 h | WWL115 vs. JU1365 | 7.69 | 2.80–21.12 | 0.003 |
| D2 | 96 h | WWL115 vs. PS1159 | 2.24 | 0.88–5.75 | 1.000 |
| D2 | 96 h | WWL115 vs. QG3759 | 0.62 | 0.22–1.74 | 1.000 |
| D2 | 96 h | WWL115 vs. ES5 | 3.28 | 1.27–8.46 | 0.359 |
| D2 | 96 h | JU1365 vs. PS1159 | 0.29 | 0.11–0.77 | 0.357 |
| D2 | 96 h | JU1365 vs. QG3759 | 0.08 | 0.03–0.23 | $< 0.001$ |
| D2 | 96 h | JU1365 vs. ES5 | 0.43 | 0.16–1.13 | 1.000 |
| D2 | 96 h | PS1159 vs. QG3759 | 0.28 | 0.10–0.75 | 0.328 |
| D2 | 96 h | PS1159 vs. ES5 | 1.46 | 0.59–3.61 | 1.000 |
| D2 | 96 h | QG3759 vs. ES5 | 5.27 | 1.94–14.30 | 0.040 |

Table S9: Survival in D2 with 0 or 96 h of preconditioning. Values are unweighted means across three biological replicates per group. 95 % confidence intervals were obtained from 20,000 bootstrap resamples.

| Species (strain) | Treatment | Animals | Survival (%) | 95 % CI |
|---|---|---:|---:|---:|
| *Panagrolaimus* sp. (WWL002) | No preconditioning | 300 | 49.0 | 29.0–77.0 |
| *Panagrolaimus* sp. (WWL002) | 96 h preconditioning | 275 | 74.2 | 38.7–94.0 |
| *P. nebliphilus* (WWL072) | No preconditioning | 250 | 23.7 | 16.0–34.0 |
| *P. nebliphilus* (WWL072) | 96 h preconditioning | 480 | 51.4 | 37.0–76.7 |
| *P. shuimeiren* (WWL115) | No preconditioning | 300 | 28.3 | 17.7–46.3 |
| *P. shuimeiren* (WWL115) | 96 h preconditioning | 300 | 71.8 | 70.7–73.3 |
| *Panagrolaimus* sp. (JU1365) | No preconditioning | 337 | 2.9 | 0.0–8.8 |
| *Panagrolaimus* sp. (JU1365) | 96 h preconditioning | 414 | 22.1 | 15.5–32.7 |
| *Panagrolaimus* sp. (PS1159) | No preconditioning | 497 | 41.8 | 17.1–55.4 |
| *Panagrolaimus* sp. (PS1159) | 96 h preconditioning | 524 | 50.6 | 36.0–73.6 |
| *Panagrolaimus* sp. (QG3759) | No preconditioning | 200 | 33.7 | 32.0–37.0 |
| *Panagrolaimus* sp. (QG3759) | 96 h preconditioning | 300 | 81.0 | 75.0–84.0 |
| *P. einhardi* (ES5) | No preconditioning | 765 | 57.7 | 48.0–67.9 |
| *P. einhardi* (ES5) | 96 h preconditioning | 887 | 40.6 | 28.1–49.2 |

Table S10: Exploratory within-strain comparisons of survival after desiccation with 96 h versus no preconditioning in D2. Contrasts were derived from a beta-binomial model including strain, preconditioning and their interaction. Odds ratios (OR) compare survival odds with versus without preconditioning. Confidence intervals are unadjusted 95% Wald intervals. Wald $p$-values were Holm-adjusted.

| Species | Strain | OR | 95% CI | $p_{\mathrm{adj}}$ |
| --- | --- | ---: | ---: | ---: |
| *Panagrolaimus* sp. | WWL002 | 3.84 | 1.38–10.66 | 0.042 |
| *P. nebliphilus* | WWL072 | 3.18 | 1.20–8.47 | 0.061 |
| *P. shuimeiren* | WWL115 | 5.79 | 2.15–15.58 | 0.003 |
| *Panagrolaimus* sp. | JU1365 | 15.95 | 2.03–125.47 | 0.042 |
| *Panagrolaimus* sp. | PS1159 | 1.51 | 0.61–3.75 | 0.369 |
| *Panagrolaimus* sp. | QG3759 | 6.98 | 2.49–19.59 | 0.002 |
| *P. einhardi* | ES5 | 0.53 | 0.21–1.32 | 0.347 |
